# Retinoic acid oppositely regulates development of retinal ganglion cells and photoreceptors in human retinal organoids and fetal retinas

**DOI:** 10.64898/2026.12.05.771628

**Authors:** Brian Guy, Clayton P. Santiago, Alessia L. Iannuzzi, Allison T. Reed, Genevieve Stein-O’Brien, Seth Blackshaw, Loyal Goff, Robert J. Johnston

## Abstract

Retinoic acid (RA) signaling is critical for cell fate specification and regionalization of the human retina during development, yet how it modulates gene expression and developmental timing across retinal cell types remains poorly understood. To determine the cell-type-specific and temporal roles of RA, we differentiated human retinal organoids in high and low RA conditions, conducted single-nucleus RNA sequencing (snRNA-seq), and applied transfer learning to map organoid developmental trajectories onto *in vivo* fetal retinal data. We find that RA regulates neurogenic progression by maintaining primary retinal progenitor cells (PRPCs) and promoting the differentiation of neurogenic retinal progenitor cells (NRPCs) to postmitotic neurons early and suppressing it later. While RA inhibits the maturation of most neuronal types including photoreceptors, it promotes specification and maturation of early-born retinal ganglion cells (RGCs). Mapping RA-regulated genes onto fetal retinal transcriptomic data shows that RGCs are enriched for RA-induced genes, whereas photoreceptors are enriched for RA-inhibited genes. Thus, RA exerts opposing effects on early- and late-born fates, coordinating cell fate specification, maturation, and gene expression across retinal cell types, providing a framework for temporally manipulating RA signaling to selectively enrich RGCs and other neuronal subtypes in organoid-based regenerative therapies.

## Introduction

Retinoic acid (RA) signaling regulates cell fate decisions across developmental contexts, including the hindbrain, limb, and spinal cord (Dubey et al., 2018; Mic et al., 2004; Nolte et al., 2019; Thompson et al., 2019; Zuo et al., 2024). In the retina, RA has been implicated in photoreceptor (PR) specification (Alfano et al., 2011; da Silva & Cepko, 2017; Hadyniak et al., 2024; Harding et al., 2024; Hussey et al., 2022; Lim et al., 2026), yet how RA coordinates the generation and maturation of the full range of retinal cell types during human retinogenesis remains unclear. In particular, it is unknown whether RA acts uniformly across cell types or exerts opposing effects on different retinal fates, promoting some while suppressing others. Here, we determine how RA regulates the development of retinal cell types in organoids and map our findings onto human fetal retina data.

RA signaling plays a conserved role in vertebrate retinogenesis, affecting the specification of PR types and subtypes. In mouse and rat, RA promotes rod generation (M. W. Kelley et al., 1994; R. A. Kelley et al., 2020). In zebrafish and other teleosts, RA similarly increases rod production while suppressing cone maturation (Dollé, 2009; Mitchell et al., 2015; Stevens et al., 2011). In chick, CYP26A1-mediated RA degradation establishes the rod-free, high-acuity area (da Silva & Cepko, 2017). In the human fetal retina, RA-metabolizing enzymes, including *CYP26A1* and the *ALDH1A* genes, are dynamically expressed during retinogenesis, suggesting that RA levels change as development progresses (da Silva & Cepko, 2017; Harding et al., 2024; Lu et al., 2020; Zuo et al., 2024). Together, these studies have largely focused on RA’s role in rod versus cone fate, whereas how RA controls specification and maturation of other retinal cell types is poorly understood.

Human stem cell-derived retinal organoids provide a genetically and pharmacologically tractable model to interrogate mechanisms of human retinal development. Organoids recapitulate major features of fetal retinogenesis, establishing their utility for investigating cell fate specification and developmental timing (Cowan et al., 2020; Eiraku et al., 2011; Eldred et al., 2018; Hadyniak et al., 2024; Hussey et al., 2022; Kaewkhaw et al., 2015; McNerney et al., 2026; Nakano et al., 2012; Sridhar et al., 2020; Wahlin et al., 2017; Zhang et al., 2026). Because RA levels can be set exogenously during differentiation, the response of each retinal cell type can be assessed under defined RA conditions, which is not feasible in fetal tissue.

Studies of human retinal organoids identified roles for RA signaling in specification of human PRs. Rods express Rhodopsin (RHO) and enable low-light vision. In organoids, the RA isomer 9-cis RA promotes rod specification (R. A. Kelley et al., 2020). Cones mediate high-acuity daytime and trichromatic color vision in humans. The three subtypes of human cones are defined by the visual pigment that they express: blue-opsin (short wavelength; S), green-opsin (medium wavelength; M), or red-opsin (long wavelength; L). In the developing human retina, these opsins are expressed in a temporal progression, first S-opsin, then M-opsin, then L-opsin (Curcio et al., 1990, 1991; Hadyniak et al., 2024; Xiao & Hendrickson, 2000). Cone subtypes are diversified by two fate decisions: (1) S vs. M/L fates, and (2) M vs. L fates (Nathans et al., 1986). We and others showed that RA regulates both decisions, promoting specification of the earlier born cell type in each case: S over M/L, and M over L (Hadyniak et al., 2024; Harding et al., 2024; Hussey et al., 2022, 2026; Lim et al., 2026). These studies established that RA regulates human PR subtype specification.

Recent work has begun to address RA’s effects beyond PRs. In human retinal organoids, RA maintains progenitor proliferation and promotes rod specification at the expense of cones, while delaying maturation across multiple cell types (Lim et al., 2026). RAR inverse agonism increased the proportions of RGCs and bipolar cells (Lim et al., 2026). Thus, RA was proposed to maintain RPCs in a proliferative state and to delay the differentiation and maturation of most retinal cell types, with rods as the exception.

*ALDH1A* genes, which encode RA-synthesizing enzymes, are expressed in RPCs and turn off as they differentiate into neurons (Lu et al., 2020; Zuo et al., 2024). These dynamics are reminiscent of the expression changes of the thyroid hormone (TH)-degrading enzyme DIO3, which is expressed in RPCs and turns off as cells mature into neurons. Based on our studies of DIO3 and TH-mediated regulation of PR development, we proposed the Hourglass Hypothesis (Hussey et al., 2026; McNerney et al., 2026). RPCs at the “top” of the hourglass express high levels of TH-degrading DIO3. As RPCs differentiate into neurons at the “bottom” of the hourglass, they turn off expression of DIO3, progressively increasing TH signaling. The declining RPC:neuron ratio drives these changes in signaling, coordinating the specification of retinal cell fates during development. Because ALDH1A enzymes synthesize rather than degrade their ligand, the same declining RPC:neuron ratio predicts the opposite trajectory for RA with high levels early that decrease during retinal development.

The early developing retina is composed of proliferating RPCs and RGCs, the first born retinal neurons (Lu et al., 2020; Masland, 2012; Zuo et al., 2024). Because *ALDH1A* genes are expressed in RPCs, the high RPC:neuron ratio at this stage is predicted to promote high RA signaling. As RPCs differentiate and the ratio declines, *ALDH1A* gene expression and RA signaling decrease, and later-born cell types are specified and mature. We hypothesize that high RA promotes RGC development and maintains RPC proliferation while suppressing development of other retinal cell types.

To address our hypothesis, we cultured human retinal organoids in high and low RA conditions and conducted single-nucleus RNA-sequencing (snRNA-seq) on days 60, 90, and 120. We find that RA regulates fate specification, gene expression, and maturation in a cell-type-specific manner, promoting the generation and maturation of RGCs while suppressing the development of other cell types including PRs. We then map our organoid data onto a fetal retina atlas via transfer learning and find that RGCs are enriched for genes induced by RA, while PRs are enriched for genes inhibited by RA. Our findings support a model in which high RA at early stages promotes RGC development while low RA later releases PRs to develop, providing a mechanism by which temporal changes in RA signaling coordinate cell-type-specific development.

## Results

### snRNA-sequencing of human retinal organoids in RA+ and RA- conditions

To investigate the effects of RA on human retinal cell type development, we cultured retinal organoids with (RA+) and without (RA-) 2 µM all-trans RA from day 42 to 120 and performed snRNA-seq on days 60, 90, and 120 (**Fig. 1A**). We generated snRNA-seq profiles of 40,165 nuclei. Nuclei and genes were filtered based on total read count, gene count, and mitochondrial and ribosomal read percentage. RNA counts were normalized by total counts, log-transformed, and scaled to unit variance.

**Figure 1.**
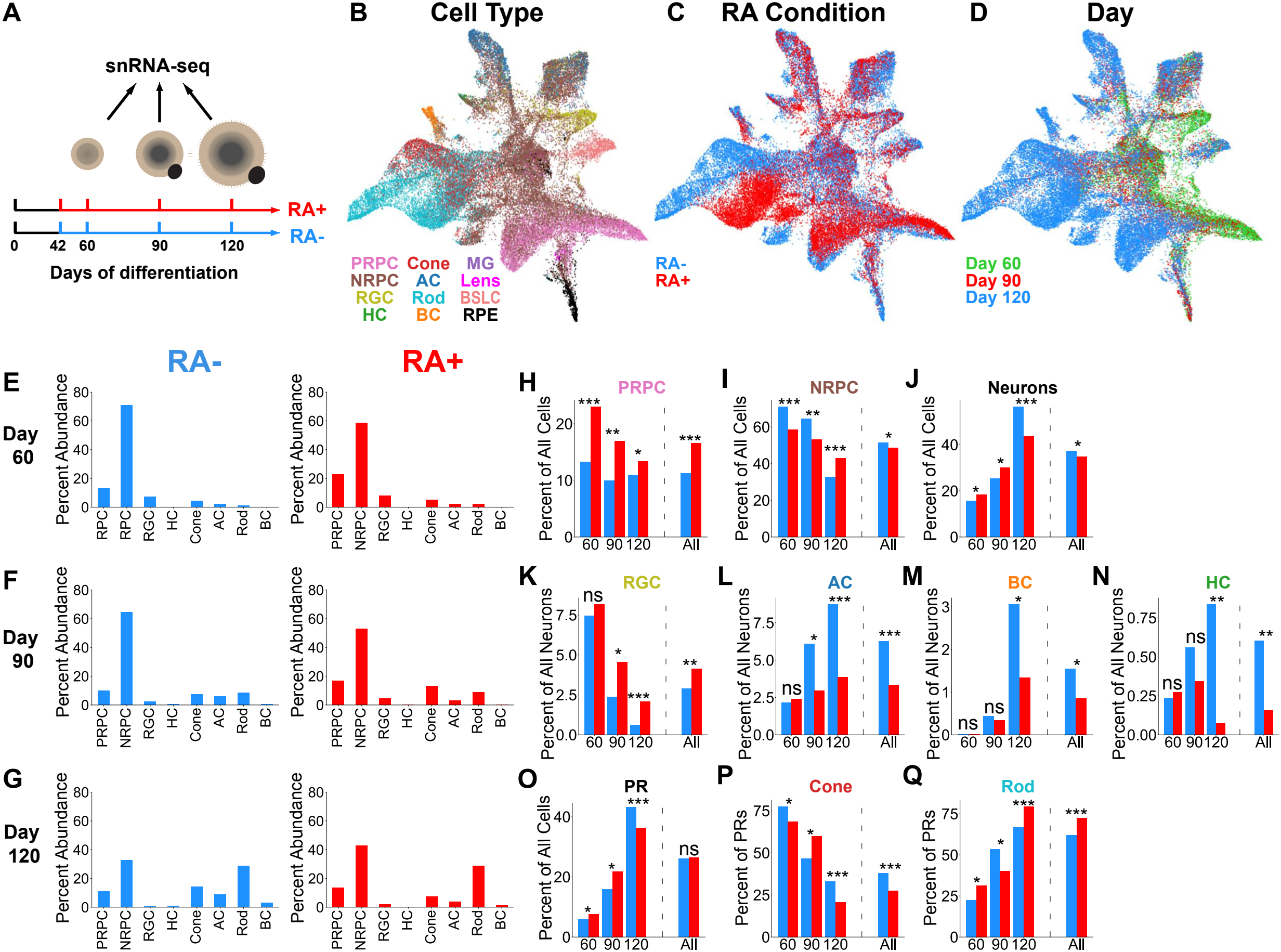
RA alters cell type proportions in human retinal organoids. (**A**) Schematic for snRNA-seq of day 60, 90, and 120 human retinal organoids grown with and without 2 µM all-trans RA. (**B-D**) UMAPs of organoid snRNA-seq experiments, colored by: (**B**) Cell Type, (**C**) RA Condition, (**D**) Day. (**E-Q**) Percent abundances for retinal cell types in RA+ and RA- conditions, by day (**E-G**) and by cell type (**H-Q**). Comparisons made across all retinal cell types in (**E-O**), and within PRs in **P** and **Q**. Cell type abbreviations for **B** and **E-Q**: PRPC: proliferating RPC, HC: horizontal cell, NRPC: neurogenic RPC, BC: bipolar cell, BSLC: brain and spinal cord-like cell, RGC: retinal ganglion cell, AC: amacrine cell, MG: Müller glia, RPE: retinal pigment epithelium, PR: photoreceptor. ns indicates not significant, * indicates p< 0.05, ** indicates p<1e-10, *** indicates p < 1e-20 by chi-squared test for proportions with Benjamini-Hochberg multiple comparisons correction.

For dimensionality reduction, we used Nonnegative Matrix Factorization (NMF), a matrix factorization algorithm, to identify 20 gene expression patterns in the dataset (Johnson et al., 2023; Stein-O’Brien et al., 2019). We identified NMF patterns with high gene loadings for known cell-type markers, suggesting that these patterns represent distinct cell-type-specific transcriptional profiles (**Fig. S1**). We then generated UMAPs from these NMF components (**Fig. 1B-D**).

To annotate retinal cell types, we used a random forest classifier trained on a human fetal snRNA-seq atlas (Breiman, 2001; Zuo et al., 2024) (**Fig. 1B**). Annotated populations expressed canonical marker genes (**Fig. S2**). The classifier identified all major retinal neuron types in both RA+ and RA- organoids (**Fig. 1B, S2**). Müller glia (MG) were detected at low frequency. Since their transcriptional profiles are similar to RPCs, we grouped MG with RPCs in subsequent gene expression analyses.

As we previously reported, retinal organoids generate non-retinal cell types, including retinal pigment epithelium (RPE), lens, and brain- and spinal cord-like cells (BSLCs) (Liu et al., 2023) (**Fig. 1B**). We identified these cell types using known markers and excluded them from downstream analyses.

### RA regulates cell type proportions

To assess the effects of RA on cell fate specification, we analyzed the relative abundance of all major retinal cell types (**Fig. 1E-G**). For both RA+ and RA- conditions, day 60 organoids were composed primarily of proliferating RPCs (PRPCs), neurogenic RPCs (NRPCs), and RGCs. The relative abundance of these cell populations decreased on days 90 and 120, consistent with the differentiation of RPCs and the death of RGCs (Zhang et al., 2026). Horizontal cells (HCs) were present at low but stable proportions across all timepoints. Amacrine cells (ACs), cones, and rods increased on days 90 and 120, with rods having the greatest increase on day 120. Bipolar cells (BCs) were sparse on days 60 and 90 and increased on day 120. Our observations are consistent with the stereotypical birth order of retinal neuron types: RGCs, HCs, cones, ACs, rods, and BCs (Cepko et al., 1996; Lu et al., 2020; Zuo et al., 2024).

To determine how RA affects neurogenic progression, we analyzed the relative abundance of cell states from PRPC to NRPC to neuron. RA increased the proportion of PRPCs at all timepoints (**Fig. 1H**), consistent with RA maintaining the PRPC pool. In contrast, RA had temporally distinct effects on NRPC and neuron states, promoting neuronal differentiation on days 60 and 90 (**Fig. 1J**) and NRPC maintenance on day 120 (**Fig. 1I**). Thus, while RA broadly expands the PRPC pool, it enhances neuronal differentiation early while suppressing it later.

We next assessed how RA affects the generation of inner retinal neuron types. RA increased the proportions of RGCs at all timepoints (**Fig. 1K**), consistent with RA promoting RGC generation. In contrast, the proportions of ACs and BCs were lower in RA+ organoids (**Fig. 1L-M**), suggesting that RA inhibits generation of these cell types. The proportions of HCs were similar between RA+ and RA- organoids (**Fig. 1N**), suggesting that RA does not substantially affect HC generation.

We then examined how RA affects the generation of PRs. RA increased the overall proportion of PRs among all cells on days 60 and 90 but decreased it on day 120 (**Fig. 1O**), consistent with RA enhancing neuronal differentiation early and suppressing it later. In both conditions, the PR pool shifted from a cone majority on day 60 to a rod majority on day 120 (**Fig. 1P-Q**), consistent with the production of cones before rods.

Comparing RA- and RA+ conditions, RA increased the rod proportion on days 60 and 120 and decreased it on day 90 (**Fig. 1P-Q**). The day 90 difference indicates an earlier cone-to-rod transition in RA- organoids, suggesting that RA slows rod maturation. Across all timepoints combined, RA increased the rod proportion and decreased the cone proportion (**Fig. 1P-Q**), consistent with the promotion of rod fate by RA in other vertebrates (M. W. Kelley et al., 1994; R. A. Kelley et al., 2020; Lim et al., 2026). We examine the effects of RA on PR maturation below.

Together, these results suggest that RA regulates multiple stages of retinal neurogenesis. RA maintains the PRPC pool, promotes neuronal differentiation early, and suppresses it later. RA promotes RGC generation and inhibits the generation of ACs and BCs. For PRs, RA promotes rod fate yet slows maturation.

### RA inhibits expression of phototransduction genes

To assess differential gene expression in RA+ and RA- organoids, we performed a pseudobulk analysis across all cell types and time points, enabling identification of the most significant gene expression changes (**Fig. 2A**). Genes associated with phototransduction, including *RCVRN*, *PDE6H*, *GUCA1C*, *GUCA1B,* and *RHO,* were more highly expressed in RA- organoids (**Fig. 2A**). Moreover, the top 5 Gene Ontology (GO) terms enriched among genes more highly expressed in RA- organoids pertained to phototransduction (**Fig. 2B**). Since phototransduction genes are predominantly expressed in PRs, these observations suggest that RA suppresses PR gene expression programs.

**Figure 2.**
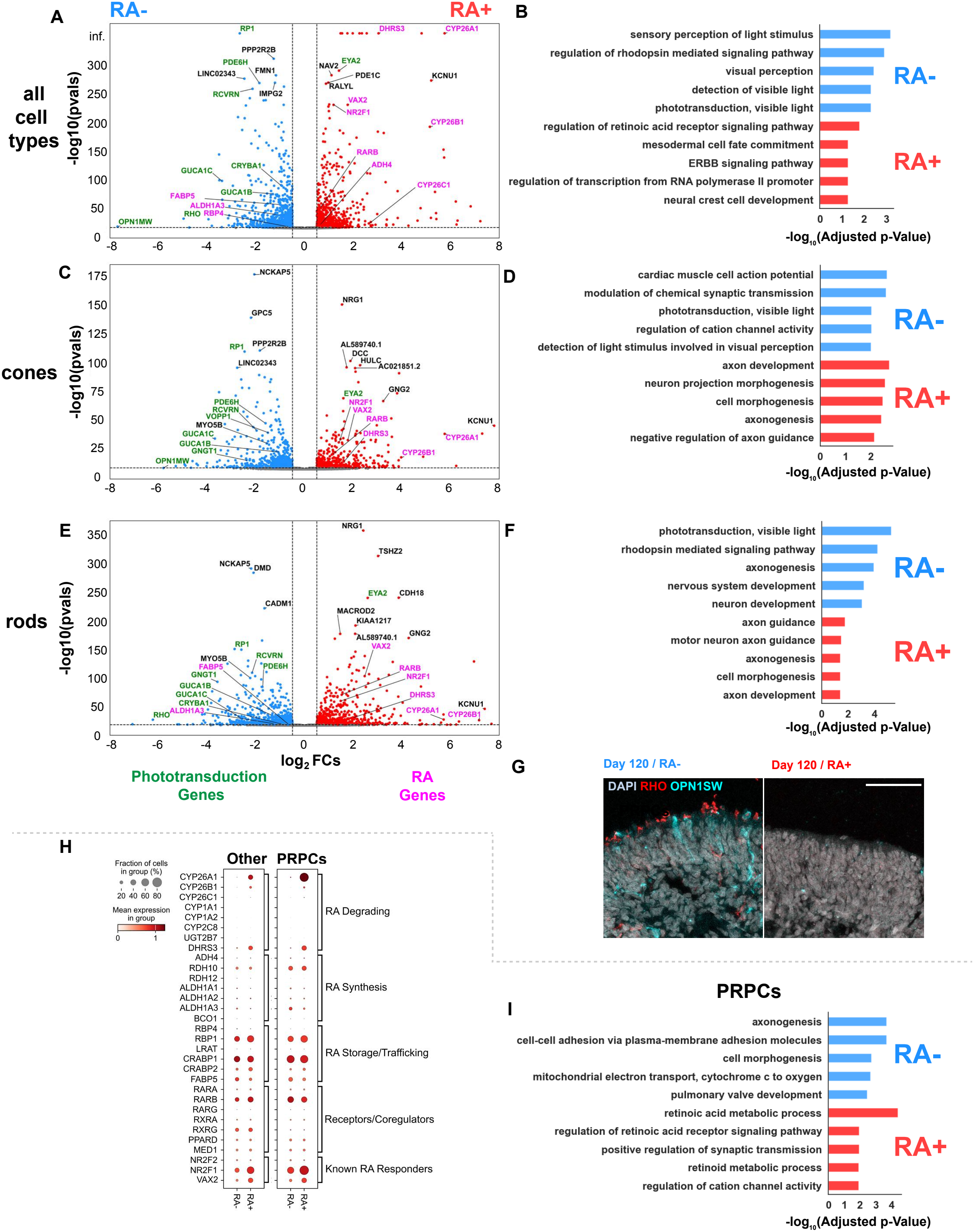
RA alters phototransduction and RA-regulatory gene expression in retinal organoids. (**A**) Volcano plot of differentially expressed genes between RA- (left, blue) and RA+ conditions (right, red). (**B**) GO analysis for biological processes of differentially expressed genes in the RA- (top, blue) and RA+ (bottom, red) conditions. (**C, E**) Volcano plots of differentially expressed genes between RA- (left, blue) and RA+ conditions (right, red) in cones (**C**) and rods (**E**). (**D, F**) GO terms for differentially expressed genes in pseudobulk differential expression analysis (DEA) in **C** and **E**, respectively. (**G**) Immunostaining of OPN1SW and RHO in RA- and RA+ organoids on day 120. Scale bar = 25 µm. (**H**) Expression of RA pathway-associated genes in PRPCs and other retinal cell types in RA- and RA+ organoids. Dot size indicates the fraction of cells expressing each gene; color indicates mean expression in the group. (**I**) GO analysis for differentially expressed genes in PRPCs in RA- (top, blue) and RA+ (bottom, red) organoids.

We next examined how RA affects gene expression specifically in cones and rods. RA- organoids expressed higher levels of phototransduction genes in cones (*PDE6H*, *RCVRN*, *GUCA1B, GUCA1C;* **Fig. 2C**) and in rods (*RHO*, *RCVRN*, *GNGT1*, *PDE6H;* **Fig. 2E**). For both cell types, phototransduction terms ranked among the top GO terms for genes more highly expressed in RA- organoids (**Fig. 2D**, **2F**), indicating that RA suppresses phototransduction gene expression in both cones and rods.

To visualize how RA affects terminal differentiation of PRs, we imaged S-opsin and RHO proteins, which mark S cones and rods, respectively. On day 120, RA- organoids displayed both S-opsin and RHO, whereas RA+ organoids showed neither (**Fig. 2G**), suggesting that RA inhibits PR maturation.

### RA regulates expression of RA regulatory genes

In RA+ organoids, RA regulatory genes, including *CYP26A1, CYP26B1, CYP26C1,* and *DHRS3,* were more highly expressed (**Fig. 2A**). The most highly induced gene was *CYP26A1* (**Fig. 2A**), which encodes an RA-degrading enzyme. Because PRPCs have been implicated in RA metabolism (Lim et al., 2026; Lu et al., 2020; Zuo et al., 2024), we analyzed how RA affected expression of RA regulatory genes in PRPCs (**Fig. 2H**). RA increased expression of genes associated with RA signaling, including RA catabolism genes (*CYP26A1, CYP26B1, DHRS3*) and known downstream transcription factor genes (*VAX2, NR2F1*) (**Fig. 2H**). Expression of the RA-synthesizing gene *ALDH1A3* was decreased (**Fig. 2H**). To broadly assess which genes were regulated by RA in PRPCs, we performed pseudobulk differential expression and GO analysis on this population. Three of the top 5 GO terms were associated with RA metabolism or regulation (**Fig. 2I, S3A**). Together, these data indicate that RA negatively autoregulates, inducing its own catabolism and repressing its synthesis in PRPCs.

### Projecting organoid cells into a human fetal retina atlas

Our analyses suggested that RA increases the proportions of PRPCs and RGCs, cell types generated early in the neurogenic progression (**Fig. 1E-H**, **1K**). This increase could reflect cells being held at earlier developmental states rather than increased production. Based on these observations, we hypothesized that RA differentially regulates the maturation state of individual retinal cell types.

To test this, we evaluated organoid cell development by embedding organoid cells into a human fetal retina atlas using transfer learning, a method that uses gene expression patterns derived from one dataset to embed and interpret gene expression patterns of another dataset (Stein-O’Brien et al., 2018, 2019).

We first applied NMF to identify 40 gene expression patterns from a human fetal retinal development atlas spanning postfertilization days 56 to 168 (Zuo et al., 2024). As with the organoid dataset, we identified NMF patterns corresponding to individual retinal cell types and subtypes and generated UMAPs from these patterns (**Fig. 3A, S4**).

**Figure 3.**
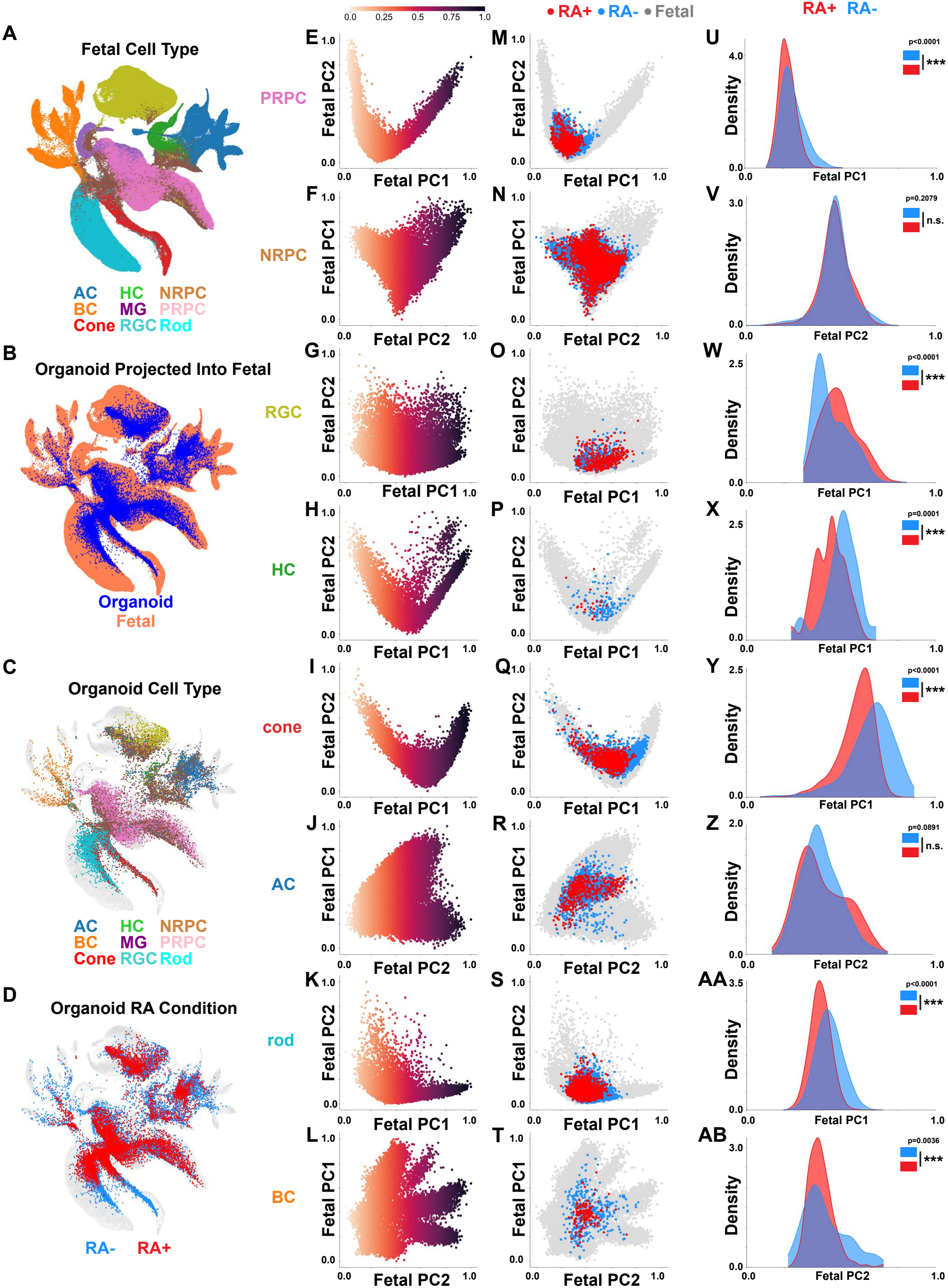
RA promotes RGC maturation and delays maturation of most other retinal cell types. (**A**) Fetal retinal atlas colored by cell type. (**B-D**) Projections of RA- and RA+ organoid cells into the atlas, colored by: (**B**) data source, (**C**) organoid cell type, and (**D**) organoid RA condition. (**E-AB**) PC projections of individual organoid and fetal cell lineages, colored by fetal pseudotime value (**E-L**), and by data source and RA condition (**M-T**). Density plots for organoid pseudotime values, colored by RA condition (**U-AB**). For most lineages PC1 approximates maturation; for the NRPC, AC and BC lineages PC2 approximates maturation (**Fig. S5**). Plots in **E-AB** separated by cell type: PRPC (**E, M, U**), NRPC (**F, N, V**), RGC (**G, O, W**), HC (**H, P, X**), cone (**I, Q, Y**), AC (**J, R, Z**), rod (**K, S, AA**), BC (**L, T, AB**). Abbreviations as in Fig. 1. P-values displayed on density plots compare RA- and RA+ organoid cells and were calculated by permutation tests.

To determine how organoid cells utilize these gene expression patterns, we projected them into the fetal dataset through transfer learning (**Fig. 3B**). Organoid cells mapped to all retinal neuron types (**Fig. 3C**), and cells from both RA+ and RA- conditions were represented across the atlas (**Fig. 3D**), indicating that organoid cells share gene expression patterns with fetal retinal cells.

In the fetal UMAP, the central area is composed of progenitors and other less mature cells (**Fig. 3A**). Organoid cells were concentrated toward the center (**Fig. 3B**), suggesting that organoid cells resemble immature fetal cells. This is consistent with prior studies showing that organoids are most similar to immature fetal retinas (Cowan et al., 2020; Lim et al., 2026; Lu et al., 2020).

### RA promotes maturation of RGCs and slows maturation of other retinal cell types

For each cell type, RA+ and RA- organoid cells were differentially located along developmental trajectories in the fetal atlas (**Fig. 3D**). To quantify differences in maturation between RA conditions, we used a pseudotime analysis. We analyzed eight cell trajectories: PRPC, NRPC, RGC, HC, cone, AC, rod, and BC (**Fig. 3E-L**).

For each trajectory, we embedded the fetal and organoid cells onto the first two principal components (PCs) computed from the fetal cells of the corresponding type. For most trajectories, PC1 showed a strong association with developmental time in the fetal data and was used to model maturation (**Fig. S5A, C-E, G**). For the NRPC, AC, and BC trajectories, PC1 described subtype fates and PC2 approximated maturation (**Fig. S5B, F, H)**.

Pseudotime scores for PRPCs (**Fig. 3M**, **3U**), HCs (**Fig. 3P**, **3X**), cones (**Fig. 3Q**, **3Y**), rods (**Fig. 3S**, **3AA**), and BCs (**Fig. 3T**, **3AB**) were lower in RA+ organoids, suggesting that RA inhibits the maturation of these cell types. In contrast, pseudotime scores for RGCs (**Fig 3O**, **3W**) were higher in RA+ organoids, suggesting that RA promotes RGC maturation. This is also consistent with RA specifying RGCs **(Fig. 1K**). NRPCs (**Fig. 3N**, **3V**), and ACs (**Fig. 3R**, **3Z**) showed no significant differences in maturation in RA+ and RA- organoids. Together, these results indicate that RA slows maturation of most retinal cell types, while selectively promoting the maturation of RGCs.

### RA promotes RGC generation and maturation

Our proportion analysis suggested that RA increases generation of RGCs, while our transfer learning indicated that RA promotes RGC maturation. To test this, we examined expression of SNCG (marks all RGCs) and RBPMS (marks mature RGCs) in RA- and RA+ organoids(Zhang et al., 2026).In RA- organoids, the density of SNCG+ cells was highest on day 60 (**Fig. 4A, M**) and decreased on days 90 (**Fig. 4B, M**) and 120 (**Fig. 4C, M**), consistent with the death of RGCs that we observed previously after day 60 of organoid development (Zhang et al., 2026).In RA+ organoids, the density on day 60 was similar to RA- organoids (**Fig. 4G, M**), increased on day 90 (**Fig. 4H, M**), and then decreased to densities resembling RA- organoids on day 120 (**Fig. 4I, M**), suggesting that RA extends the window of RGC generation.

**Figure 4.**
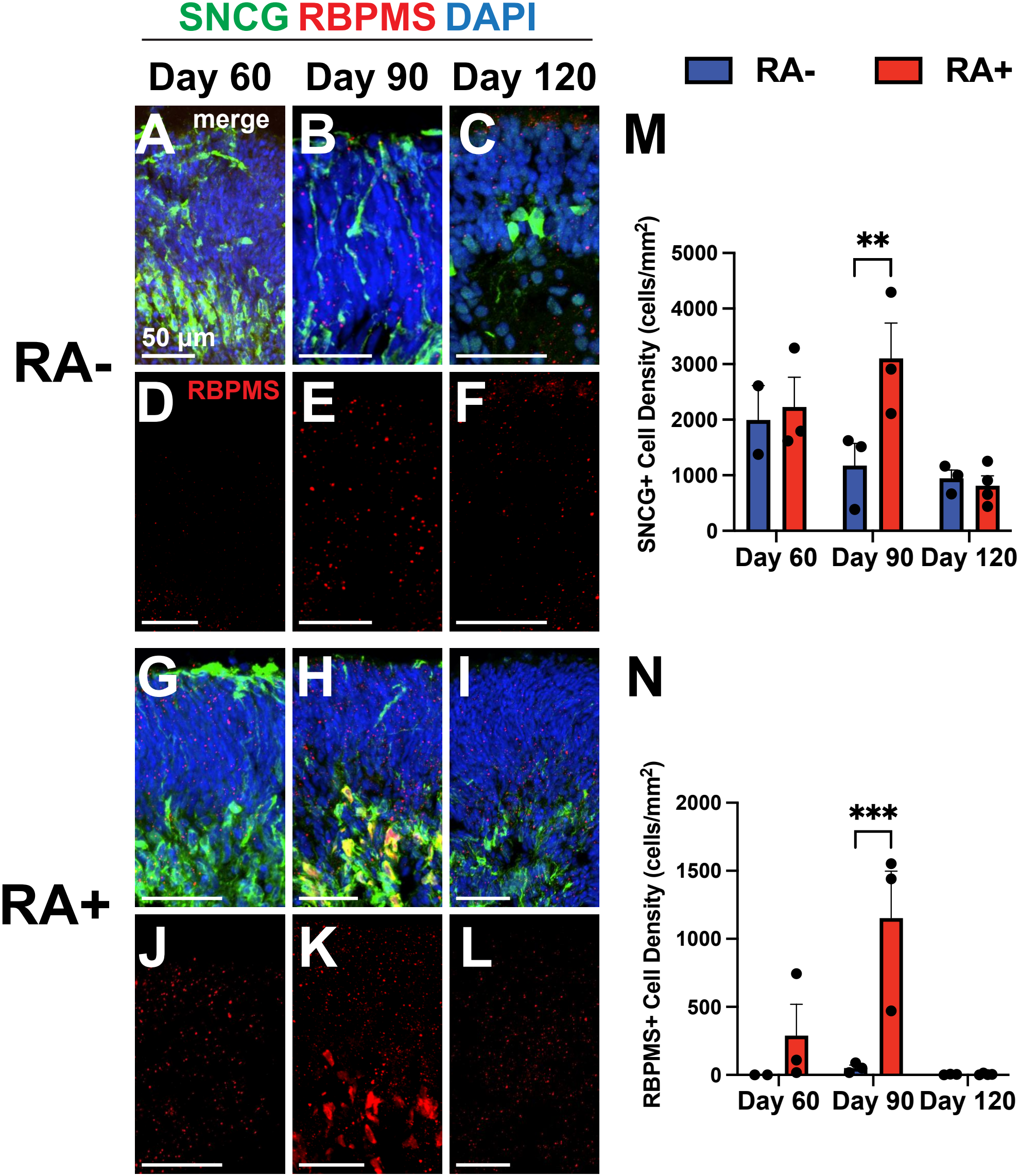
RA promotes RGC generation and maturation. (A-L) Green = SNCG, red = RBPMS, blue = DAPI. Scale bar = 50 µm. (A-F) RA- organoids on days 60, 90, 120. (G-L) RA+ organoids on days 60, 90, 120. (A-C, G-I) Merge. (D-F, J-L) RBPMS only. (M-N) Statistical significance was determined by two-way ANOVA. ** indicates p < 0.01, *** indicates p < 0.001. (M) SNCG+ cell density. (N) RBPMS+ cell density.

We next focused on RGC maturation, assessed by RBPMS expression. In RA- organoids, the density of RBPMS+ cells was minimal on day 60 (**Fig. 4D, N**), increased slightly on day 90 (**Fig. 4E, N**), and returned to minimal on day 120 (**Fig. 4F, N**), indicating that few RGCs reached the RBPMS+ state and those that did were lost by day 120. In contrast, in RA+ organoids, the density of RBPMS+ cells was higher than in RA- organoids on day 60 (**Fig. 4J, N**), increased significantly on day 90 (**Fig. 4K, N**), and decreased to minimal density on day 120 (**Fig. 4L, N**), suggesting that RA promotes RGC maturation and RBPMS expression by day 90 and that mature RGCs die by day 120.

Together, these data support our proportion and pseudotime analyses indicating that RA promotes RGC generation and maturation.

### Establishing an RA signature score

We next investigated how RA-regulated genes are expressed during human fetal retina development. To do this, we established an RA signature score, a single metric for the expression of RA-regulated genes.

To develop the RA signature score, we identified RA-regulated genes in retinal organoids by comparing gene expression between RA+ and RA- conditions for each cell type (**Fig. 5A**). From our differential expression analysis (DEA), we generated Wald statistics, a quantitative measure of how strongly a gene’s expression is associated with RA treatment (**Fig. 5B**). These statistics were computed gene-wise across all cell types to capture RA’s cell-type-specific effects. They were then summed into a shared RA latent space that captures gene expression patterns enriched for RA-associated transcriptional programs while minimizing cell type abundance bias (**Fig. 5B**).

**Figure 5.**
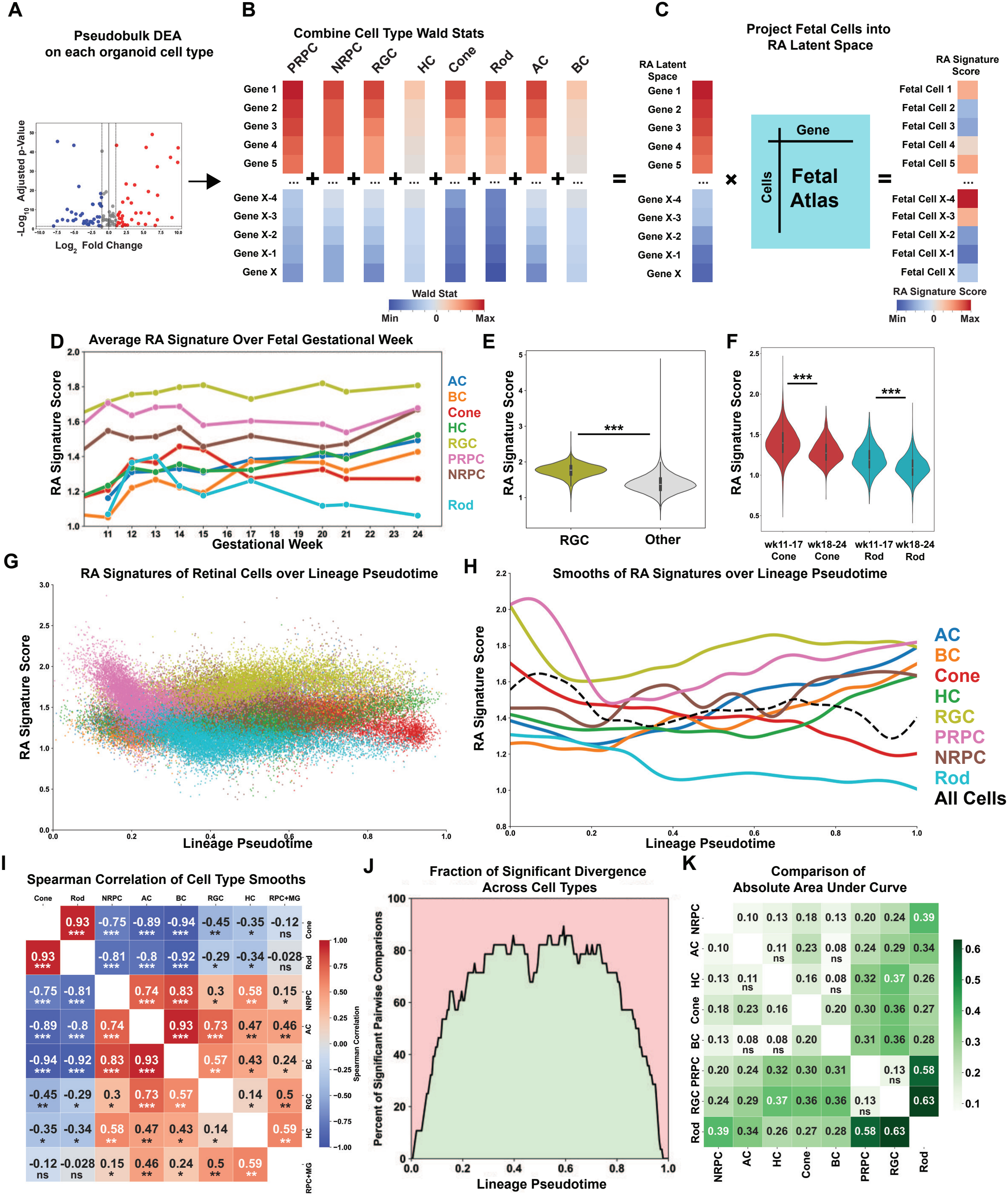
Dynamic, cell-type-specific utilization of RA-regulated genes in human fetal retina development. (**A-C**) Schematic for embedding fetal cells into an RA signature space informed by organoid RA perturbations. **(A)** Pseudobulk differential expression is performed on each cell type individually from our organoid dataset. **(B)** Wald statistics are summed, gene-wise, to create a retinal RA latent space. **(C)** Cells from a fetal retinal atlas (Zuo et al., 2024) are projected into the RA latent space by matrix multiplication to yield their RA signature. **(D)** Average RA signatures of retinal cell types plotted over gestational week. **(E)** Comparison of RA signatures for RGCs and other cell types. **(F)** Comparison of RA signatures from early (at or before 17 weeks) and late (after week 17) rods and cones. **(G)** RA signature scores of fetal retinal cells plotted over their pseudotime trajectory, colored by cell type. **(H)** RA signature smooths of each cell type. Dashed line is a model trained on all cells. **(I)** Heatmap of Spearman correlations between all pairwise cell type comparisons, ordered by similarity. **(J)** Percent of pairwise cell type comparisons showing significant divergence at each pseudotime point. **(K)** Heatmap of the differences in area under the curve for all pairwise cell type comparisons, ordered by similarity. ***: p<0.0001 in **E, F**. In **I**, * indicates p< 0.05, ** indicates p<1e-10, *** indicates p < 1e-20 ns is not significant. In **K**, all comparisons significant unless denoted ns. See Methods for statistical test.

Fetal retinal cells were then projected into this space, with each cell assigned an RA signature score (**Fig. 5C**). This score reflects how a cell’s transcriptomic profile aligns with the learned RA-associated gene expression program: cells with high scores expressed more RA-induced genes, whereas cells with low scores expressed more RA-inhibited genes. By tracking these RA signature scores across both gestational age and pseudotime, we assessed how RA-associated transcriptional states change as the retina differentiates.

### Dynamic, cell-type-specific utilization of RA-regulated genes in human fetal retinal development

RA signature scores changed over gestational time in a cell-type-specific manner (**Fig. 5D**), suggesting differential responses to RA signaling. RGCs showed the highest scores of any cell type across gestational weeks 11 to 24 (**Fig. 5D**) and RA signature scores pooled across all time points were significantly higher for RGCs than all other cell types combined (**Fig. 5E**). After developmental week 17, rods showed the lowest scores, followed by cones (**Fig. 5D**, **5F**), consistent with the downregulation of phototransduction genes observed in RA+ organoids (**Fig. 2A-F**).

We next used a Generalized Additive Model (GAM), a flexible regression framework that models a response as a smooth, non-linear function of a predictor, to describe RA signature scores over pseudotime. A GAM with separate smooth terms per cell type, which allows each cell type to follow its own trajectory, explained substantially more variance than a global model assuming a shared trajectory (pseudo-R² = 0.72 vs. 0.12, **Fig. 5G-H**), consistent with differential utilization of the RA-associated transcriptional program across cell types.

To quantify differences in how cell types utilize RA over development, we performed three types of pairwise comparison across all cell type smooths (**Fig. 5I-K**). To evaluate the similarity of cell type RA signature trajectories, we computed Spearman correlations on simulated points along their smooths (**Fig. 5I**). PRs were positively correlated with each other ( =0.93) and were negatively correlated with most other cell types, most strongly with ACs and BCs (**Fig. 5I**). RPCs and interneurons showed positive correlations with other RPCs and interneurons, and RGCs correlated positively with ACs and BCs (**Fig. 5I**). This analysis indicates that PRs have similar RA signature trajectories that are distinct from those of other retinal cell types.

To determine when cell types diverge in their RA signature trajectories over pseudotime, we applied a Wald-like test comparing predicted GAM smooths across pseudotime. For each cell type pair, we computed a z-statistic at simulated pseudotime points and identified regions of significant divergence (**Fig. S6**). To summarize global divergence patterns, we plotted the fraction of significantly diverging comparisons at each pseudotime point (**Fig. 5J**). Divergence was highest during mid-trajectory (pseudotime 0.2–0.8), whereas both early and late pseudotime showed reduced divergence (**Fig. 5J**), reflecting convergence of RA signature scores in early progenitors and early terminal states, as well as in late progenitors and mature neurons.

Finally, we computed the absolute difference in the area under the curve (AUC) for each pair of cell type trajectories (**Fig. 5K**, **S6**). The greatest difference was observed between RGCs and rods (RGC vs. rod = 0.63), consistent with their contrasting RA signature dynamics. By contrast, interneurons (i.e. AC, BC, HC) showed minimal, nonsignificant differences (HC vs AC = 0.11; BC vs AC = 0.08; HC vs. BC = 0.08) (**Fig. 5K**), suggesting similar RA-associated transcriptional trajectories. PRPCs and RGCs also did not differ significantly (PRPC vs. RGC = 0.13), consistent with RA acting similarly on progenitors and the earliest-born neurons. All remaining pairwise comparisons were significant, highlighting the distinct RA signature dynamics of PRs relative to other retinal cell types (**Fig. 5K**).

Taken together, these data demonstrate that the usage of RA-regulated genes over retinal development is cell-type-specific. RGCs and PRs exhibit the greatest differences, while interneuron cell types exhibit the greatest similarities. RGCs express genes that are promoted by RA as evidenced by their high RA signature, and PRs predominantly express genes inhibited by RA.

## Discussion

Here we studied how RA affects fate specification, cell maturation, and gene expression in human retinal organoids, and related our findings to the development of the human fetal retina. In organoids, RA controls the ratios of cell types, expanding the PRPC pool and promoting RGCs and rods while suppressing cones, ACs, and BCs. RA also acts on neurogenic progression in a stage-dependent manner, promoting neuronal differentiation early and suppressing it later (**Fig. 1**). RA inhibits the expression of phototransduction genes, while inducing the expression of RA metabolism genes (**Fig. 2**). RA accelerates RGC development and slows the maturation of most other cell types (**Fig. 3**, **4**). Relating our findings to *in vivo* fetal retinal development, RA exerts opposing effects on early- and late-born fates, inducing more genes in RGCs and inhibiting more genes in PRs (**Fig. 5**). Our study highlights the temporal and cell-type-specific responses of retinal cells to RA in human retinas and retinal organoids.

The RA-synthesizing enzymes ALDH1A1 and ALDH1A3 are highly expressed early in human retinal development and decline over time, whereas the RA-degrading enzyme CYP26A1 shows the opposite pattern (Hadyniak et al., 2024; Harding et al., 2025; Lim et al., 2026; Sakai et al., 2004; Zuo et al., 2024). These dynamics suggest that RA signaling is strongest early and diminishes as development proceeds. Below, we examine how these changes in RA signaling relate to the development of individual retinal cell types.

### Progression from PRPCs to NRPCs to neurons

Cells progress from PRPC to NRPC to neuron during development (Lu et al., 2020; Zuo et al., 2024). PRPCs were more abundant yet less mature in RA+ conditions (**Fig. 1H, 3M, 3U**), suggesting that RA inhibits neurogenic progression at the progenitor level. RA had opposite effects on the NRPC-to-neuron step over time. On days 60 and 90, neurons were more abundant in RA+ organoids (**Fig. 1J**), indicating that RA promoted differentiation of the NRPCs that were generated. On day 120, NRPCs were more abundant and neurons were fewer in RA+ organoids (**Fig. 1I**, **1J**), indicating that cells exited the PRPC state but accumulated at the next step. These findings suggest that RA maintains the PRPC pool throughout development, while favoring differentiation early and blocking it late.

### RA promotes development of RGCs

RGCs are the earliest-born retinal neuron population. In our studies, RA increased the proportion of RGCs at all timepoints (**Fig. 1K**) and shifted the peak of SNCG+ RGC density from day 60 to day 90 (**Fig. 4M**), indicating that RA extends the window of RGC generation. RGCs were also the only cell type whose pseudotime scores shifted rightward in RA+ organoids (**Fig. 3O**, **3W**) and the density of RBPMS+ cells was significantly higher in RA+ organoids on day 90 (**Fig. 4N**), consistent with RA advancing RGC maturation while delaying maturation of most other cell types. Analysis of an independent dataset from the fetal retina showed that RA signature scores were highest in RGCs among all cell types and increased as RGCs developed (**Fig. 5D**, **5E**). These observations suggest that high RA signaling early promotes generation and maturation of the early-born RGCs.

A recent report examined how RA regulates development of retinal cell types in human retinal organoids (Lim et al., 2026). This study found that RA inhibits neurogenic progression, promotes rod fate over cone fate, and delays maturation across multiple cell types. In that study, the authors cultured organoids in several conditions that activated or suppressed RA signaling and conducted scRNA-seq on day 112. As RGCs were under 5% of cells, the authors cited concerns about potential technical artifacts. To address this, they conducted flow cytometry on organoids containing a POU4F2 (BRN3B)-based reporter. RAR inverse agonism increased the proportion of POU4F2-mCherry RGCs at 10 and 16 weeks (days 70 and 112). The authors interpreted their data as showing that low RA increases RGCs.

Their data are also consistent with an alternative interpretation, starting with the regulation of POU4F2 by RA. Our snRNA-seq experiments characterized three timepoints, days 60, 90, and 120, capturing RGCs at proportions well above those recovered at day 112 (**Fig. 1E-G**) and providing statistical power to analyze RGC proportions and differential gene expression. Our previous studies found that RGC birth and total population are highest on day 60 and decrease on days 90 and 120 (Zhang et al., 2026). POU4F2 is highly expressed during and shortly after RGC genesis and declines as RGCs mature (Luo et al., 2019). In our snRNA-seq experiments, RA suppressed POU4F2 (**Fig. S3C**) and increased the proportion (**Fig. 1K**, **4M**) and maturity (**Fig. 3O, 3W, 4N**) of RGCs. Since POU4F2 expression declines as RGCs mature, and RA promotes maturation, the reduction in POU4F2-mCherry RGCs in RA+ conditions (Lim et al., 2026) could reflect POU4F2 levels falling below the threshold for reporter detection, while the increase under RAR inverse agonism could reflect RGCs maintaining higher expression. Therefore, both datasets are consistent with a model in which high RA signaling early promotes generation and maturation of the early-born RGCs.

### RA inhibits maturation of PRs and promotes rods over cones

Previous studies found that RA promotes specification of human rods and early cone subtypes in human retinal organoids (Hadyniak et al., 2024; Harding et al., 2025; Hussey et al., 2026; R. A. Kelley et al., 2020; Lim et al., 2026). Consistent with these findings, we find that RA promotes the generation of rods over cones (**Fig. 1P-Q**). RA increases the proportion of PRs on days 60 and 90 and decreases it on day 120, with a minimal net effect across timepoints (**Fig. 1O**), but suppresses expression of phototransduction genes (**Fig. 2A-F**) and inhibits maturation (**Fig. 2G, 3Q, 3S, 3Y**, **3AA**), consistent with previous work (Lim et al., 2026). In the fetal retina, PRs display decreasing RA signature scores over gestational time and pseudotime (**Fig. 5D, 5F, 5H**). Because low scores reflect expression of RA-inhibited genes, this suggests that these genes are progressively derepressed in PRs as RA levels decrease during development. Thus, RA acts on PRs in two ways, regulating rod versus cone specification while holding PRs in an immature state, so that maturation proceeds only as RA declines late in development.

### Differential effects of RA on ACs, HCs, and BCs

Beyond RGCs and PRs, RA also regulates development of retinal interneurons. How RA signaling regulates development of ACs and HCs had not been directly investigated previously. We found that RA reduced the proportion of ACs (**Fig. 1L**) but had no significant effect on HC generation (**Fig. 1N**). RA inhibited maturation of HCs (**Fig. 3P**, **3X**) but did not significantly alter maturation of ACs (**Fig. 3R**, **3Z**). RA suppressed generation and maturation of BCs (**Fig. 1M**, **3T, 3AB**), consistent with previous work (Lim et al., 2026). ACs, HCs, and BCs behaved similarly in the fetal retina, with correlated RA signature scores that rose over pseudotime (**Fig. 5H-I**). Across lineage pseudotime, ACs and BCs showed the strongest anticorrelation with PRs of any cell type pair, gaining RA-responsive gene expression as PRs lost it (**Fig. 5I**). Together, RA delayed maturation of HCs and BCs and reduced AC and BC proportions in organoids, while ACs and BCs increased expression of RA-responsive genes as development proceeded in the fetal retina.

### Negative autoregulation of the RA signaling pathway

In addition to the negative regulation of phototransduction genes (**Fig. 2A-G**), RA had the most significant effects on RA-regulatory genes in PRPCs (**Fig. 2H-I**). Among the RA-regulatory genes, RA induced RA catabolism genes including *CYP26A1, CYP26B1,* and *DHRS3*, and inhibited the RA-synthesizing gene *ALDH1A3*. The induction of RA-degrading genes and suppression of an RA-synthesis gene together suggest that RA pathway activity is subject to negative autoregulation. These observations are consistent with prior work reporting similar feedback with the strongest response in RPCs and MG (Lim et al., 2026). In zebrafish, frog, and mouse, and in human liver cells, negative feedback of the RA pathway is thought to confer robustness in developmental processes (D’Aniello & Waxman, 2015; O’Connor et al., 2022; Parihar et al., 2021; Topletz et al., 2015; White et al., 2007), suggesting that RA pathway feedback may play a similar role in the retina.

Analogous negative autoregulation occurs for the TH signaling pathway. TH-degrading Type 3 iodothyronine deiodinase (DIO3) and TH interact in a feedback loop in which DIO3 degrades TH, and TH in turn activates *DIO3* expression (McNerney et al., 2026). This local negative feedback is distinct from the systemic feedback of TH signaling along the hypothalamus-anterior pituitary-thyroid axis (Bianco & Kim, 2006; Williams & Bassett, 2011). Thus, in addition to the opposing temporal gradients of RA and TH signaling during retinal development, both pathways are regulated by negative feedback that buffers against excessive or insufficient signaling.

### The robustness of human retinal organoid development

Organoids are often criticized for heterogeneity and for failing to recapitulate aspects of *in vivo* biology. Less appreciated is the developmental robustness characteristic of human retinal organoids. Early manipulations of signaling pathway activity direct stem cells to form retinal tissue, but once retinal differentiation is established, most organoid protocols require few additional interventions. This suggests that retinal tissue possesses inherent mechanisms capable of robustly generating the main classes of cells, despite repeated cycles of media depletion and replenishment. Our study suggests that negative autoregulation of RA signaling is one such mechanism, buffering fluctuations in RA levels while overall pathway activity declines over time.

One important source of RA regulation not captured in current organoid systems is the retinal pigment epithelium (RPE). Although RPE arises in organoids (Fig. 1B), it does not form the apposed, polarized layer that contacts the photoreceptors *in vivo*. The RPE expresses both RA-synthesizing (*ALDH1A3)* and RA-degrading (*DHRS3)* genes (Feng et al., 2010; Li et al., 2000), suggesting that the RPE may contribute to RA regulation in the developing retina in addition to its well-characterized function in maintaining PR metabolism in the mature retina. Developing methods to incorporate RPE into retinal organoid systems in physiologically relevant ways will be essential to model how RPE contributes to RA regulation and developmental robustness.

### The hourglass hypothesis for regulation of retinal developmental timing

RA and TH signaling play opposing roles in PR development. TH coordinates PR development timing and cell fate stability in human retinal organoids (Eldred et al., 2018; Hadyniak et al., 2024; Hussey et al., 2026; McNerney et al., 2026). TH-degrading DIO3 is expressed in RPCs and turns off as they differentiate into neurons, resulting in increased TH signaling over retinal development. Genetically and pharmacologically increasing TH signaling advances PR development, alters subtype specification, and drives cell fate conversion (Eldred et al., 2018; Hadyniak et al., 2024; Hussey et al., 2026). Thus, RA slows PR development early (**Fig. 2**, **3**), while TH promotes PR maturation late.

We previously proposed the hourglass hypothesis to explain how TH signaling is timed during retinal development (McNerney et al., 2026). Because DIO3-expressing RPCs are abundant early, TH signaling is held low. As RPCs differentiate into neurons, the proportion of DIO3-expressing cells declines, relieving TH degradation and allowing TH signaling to rise. The “hourglass” therefore reflects an emergent property of the changing RPC:neuron ratio, whereby shifts in retinal cellular composition help coordinate developmental timing.

Our findings suggest that RA signaling may represent a complementary arm of this framework, operating in the opposite temporal direction. RA-synthesizing enzymes such as ALDH1A1 and ALDH1A3 are enriched in RPCs and decline over developmental time, consistent with high RA signaling early and reduced RA signaling as differentiation proceeds. In this context, our data expand the hourglass hypothesis by suggesting that RA levels may also be regulated by changes in retinal cell composition. This model is consistent with our observations that RA promotes the generation and maturation of early-born RGCs, delays PR maturation, and slows HC and BC maturation while exerting subtype-specific effects on specification. Together, these findings support a model in which high RA signaling early in development favors early retinal programs, whereas declining RA signaling as RPCs are depleted helps permit later developmental events.

Several important questions arise from this framework. How do RA and TH coordinate and trigger specific developmental events, acting cooperatively or competitively? Considering that at least eight nuclear hormone receptors mediate RA and TH signal transduction, disentangling their interactions remains a significant challenge. What other signals are regulated by an hourglass mechanism? Several pathways, including NOTCH and WNT, display RPC-enriched expression of regulators and temporal roles in retinal development, suggesting a broader role for this mechanism. How general is this mechanism beyond the retina? Intrinsic transcriptional programs are well-established drivers of neuronal subtype specification (Cepko et al., 1996), but the mechanisms by which extrinsic signaling is temporally coordinated during neurogenesis remain poorly understood. The hourglass hypothesis offers a framework in which the changing ratio of progenitors to neurons dynamically regulates extrinsic signaling to orchestrate developmental timing, a principle that may extend to other contexts in which neurons are generated from progenitor pools over time, such as in the cortex (Koo et al., 2023; Toma et al., 2014).

## Materials and Methods

### Organoid Culture

#### Cell line maintenance

H7 ESCs (WA07, WiCell) were used for differentiation. Stem cells were maintained in mTeSR1 (85857, StemCell Technologies) on 1% (v/v) Matrigel-GFR™ (354230, BD Biosciences)-coated dishes and grown at 37°C in a HERAcell 150i or 160i incubator (Thermo Fisher Scientific) at 10% CO_2_ and 5% O_2_. Cells were passaged every 4-5 days according to confluence as described (Wahlin et al., 2017). Cells were passaged with Accutase (SCR005, Sigma) for 7-12 minutes and dissociated to single cells. Cells in Accutase were added 1:2 to mTeSR1 with 5 µM Blebbistatin (B0560, Sigma), and pelleted at 150 x g for 5 minutes. Cells were resuspended in mTeSR1 with 5 µM Blebbistatin, cell density was determined, and cells were plated at 5,000-15,000 cells per well in a prepared 6-well Geltrex-coated plate. Cells were fed with mTeSR1 48 hours after passaging and every subsequent 24 hours until passaged again. To minimize cell stress, no antibiotics were used. Cell lines were tested monthly for mycoplasma using MycoAlert (LT07, Lonza).

#### Cell culture media

**Stem cell media:** mTeSR1

**NIM-AMASS (neural induction medium – AMASS):** 1% N2 supplement (17502048, ThermoFisher), 1% MEM NEAA, 2 μg/mL heparin (H3149, Sigma-Aldrich) in DMEM/F12 with GlutaMAX supplement (10565018, Gibco)

**3:1 medium:** 24% F12 with GlutaMAX (31765035, Gibco), 2% B27 supplement minus Vitamin A, 1% MEM NEAA, 1% penicillin-streptomycin in DMEM with high glucose, GlutaMAX, pyruvate (10569010, Gibco)

**3:1* medium:** 22% F12 with GlutaMAX, 2% B27 supplement minus Vitamin A, 1% MEM NEAA, 1% penicillin-streptomycin, 10% heat-inactivated FBS, 100 μM taurine in DMEM with high glucose, GlutaMAX, pyruvate

**N2 medium:** 24% F12 with GlutaMAX, 1% N2 supplement, 1% MEM NEAA, 1% penicillin-streptomycin, 10% heat-inactivated FBS, 100 μM taurine, in DMEM with high glucose, GlutaMAX, pyruvate

**Retinoic acid treatment:** Stocks of 10.4 mM retinoic acid (ATRA; R2625, Sigma) were made in DMSO. Retinoic acid was added to media for a final concentration of 2.08 μM (referred to as 2 μM throughout) from day 42 until the end of the differentiation.

### Organoid differentiation

Organoids were differentiated from H7 WA07 ESCs. ESC cultures were monitored for spontaneous differentiation and only well-maintained cultures were used for differentiation. Organoids were regularly monitored for health and were culled if retinal tissue was not apparent.

AMASS differentiation was performed as described (Cowan et al., 2020). AggreWell 800 plates (34811, StemCell Technologies) were prepared on the day of differentiation by rinsing wells to be used with Anti-Adherence Rinse Solution (07010, StemCell Technologies) as per manufacturer’s directions. Wells were washed once with mTeSR1, 1 mL mTeSR1 with 5 μM Blebbistatin was added, and the plate was left in hypoxia at 37°C until differentiation. ESCs were passaged in Accutase for 10-12 minutes at 37°C and dissociated to single cells through Accutase treatment and trituration. Cells were resuspended to a final density of 210,000 cells per well (700 cells per microwell) in 0.5 mL and this suspension was added to one prepared well of the microwell plate and returned to hypoxia at 37°C.

On day 1, aggregates were fed in the AggreWell plate by exchanging 500 μL mTeSR1 with 500 μL NIM-AMASS. Day 2 received a 750 μL media replacement. Days 3-6 received a full media exchange with NIM-AMASS, being careful not to disturb the aggregates. On day 7, aggregates were transferred in NIM-AMASS to a prepared Geltrex-coated 6-well plate, distributed between 3 wells of the 6-well plate per 1 well of the AggreWell plate, and allowed to adhere for 24 hours.

On days 8-15 the adherent aggregates were fed daily with full media replacement with NIM-AMASS. Days 16-27 were fed similarly but with 3:1 media.

Plates were scraped using a checkerboard scraping method on day 28. Tissue was fragmented through additional trituration, washed three times in DMEM, and transferred to 10 cm petri dishes in 3:1 media. From day 28 until the end of the differentiation, organoids were fed three times per week in 10 cm petri dishes.

Organoids were fed with 3:1 media from day 28 to day 41, 3:1* from day 42 to 97, and N2 from day 98 until the end of differentiation. Media was supplemented with 2 μM all-trans RA from days 42-120 or an equal volume of DMSO from day 42 until the end of differentiation. All other pharmacological treatments were initiated at the onset of 3:1* media unless otherwise specified.

### Single-nucleus RNA sequencing and analysis

#### Library preparation and preprocessing

Five to seven organoids were collected at day 60, 90, and 120, and optic vesicles were excised to enrich for retinal tissue. Media was aspirated from the organoid optic vesicles, and the tissue was submerged in liquid nitrogen to flash freeze. Organoid samples were stored at -80°C until their library preparation, to reduce batch effect across samples. Single nucleus multiomics was performed following the CG000338 library construction protocol from 10x Genomics. Libraries were sequenced on an Illumina NovaSeq 6000 through Psomagen sequencing services. Reads were aligned to the GRCh38 human reference genome with CellRanger 8.0, and the resulting nucleus-by-gene count matrix was processed with the *scanpy* package (Wolf, Angerer, & Theis, 2018).

Nuclei were retained if they had fewer than 15% of counts mapped to mitochondrial genes and between 1,000 and 20,000 unique molecular identifiers (UMIs). Nuclei from individual datasets were merged, normalized, and log transformed with the percentage of mitochondrial counts and ribosomal counts used as variables for the *regress_out* function. Nonnegative Matrix Factorization (NMF, *sklearn,* n_components = 20) was used for dimensionality reduction. n_components for NMF was selected based on a PCA of the data. Leiden clusters were calculated and UMAP coordinates were generated with the *leiden* and *umap* tools.

#### Cell type annotation and transfer learning

To call cell types, we used a random forest classifier trained on fetal snRNA-seq data (Zuo et al., 2024). The top 100 differentially expressed genes between fetal cell types were selected using scanpy’s *rank_genes_groups* tool, and used to train the classifier (*sklearn RandomForestClassifier,* n_estimators = 100, max_features = None). The organoid dataset was subset to these genes for classification and nuclei were assigned their highest probability cell type. For organoid nuclei with low probability scores, manual annotations were used from the fetal snRNAseq.

To validate the classifier, NMF (n_components = 40) was used to identify gene expression patterns from a human fetal retina development atlas. Organoid nuclei were projected onto these NMF components using scProject’s *Elastic_Net* tool (Stein-O’Brien et al., 2019). To visualize organoid nuclei in the same space as fetal cells, a UMAP was made from the fetal NMF components, and organoid nuclei were projected onto this space using UMAP’s *transform* tool.

#### Pseudobulk differential expression and Gene Ontology analysis

To investigate global gene expression changes due to RA treatment, we used a pseudobulk method. Briefly, counts were summed across nuclei within the RA+ and RA- conditions, and differentially expressed genes were identified using the *decoupler* and *pydeseq2* packages (Badia et al., 2022). For day-specific and cell-type-specific pseudobulk analyses, data were subset to their corresponding developmental timepoints and cell types. Subsequent Gene Ontology analyses were performed using *gseapy* and *Enrichr*, using the GO_Biological_Processes_2018 library (Chen et al., 2013; Kuleshov et al., 2016; Xie et al., 2021). For Figure 2H, RA-associated genes were plotted using *scanpy*’*s dotplot* function.

#### Pseudotime analysis

To quantify developmental progression along a cell fate trajectory, cell types from the fetal and organoid datasets were subset and assigned a pseudotime value. For each cell type, embeddings were generated from the first two fetal principal components (PCs) and organoid nuclei were projected onto them using *scProject* as described above. For all lineages except NRPCs, BCs, and ACs, PC1 approximated developmental progression. For these three lineages, PC1 represented subtypes, while PC2 approximated developmental progression. We next evaluated the differences in pseudotime via a permutation test on the appropriate PC. For each lineage, the data were downsampled to equal numbers of nuclei from RA+ and RA- organoids.

#### RA signature score calculation

We identified retinoic acid (RA)-responsive genes in our organoid dataset using a pseudobulk differential expression approach. For each annotated cell type, counts from individual nuclei were aggregated by sample and condition (RA+ vs. RA-) across all timepoints. Differential expression was performed using a Wald test in *pydeseq2*, yielding a gene-wise Wald statistic for each cell type. To construct a unified representation of RA responsiveness, Wald statistics for each gene were summed across cell types, generating a common latent space that minimized the influence of differences in cell type abundance.

Cells from the fetal retina development atlas (Zuo et al., 2024) were projected into this latent space via matrix multiplication (*numpy.matmul*), and each cell was assigned an RA signature score, reflecting how closely its transcriptional profile aligned with the RA-responsive program defined in organoids. For each fetal cell type, scores were plotted along pseudotime for the corresponding developmental lineage, enabling assessment of how the RA signature changes during maturation.

To assess cell-type-specific patterns of RA responsiveness, we modeled RA signature scores as a smooth function of pseudotime using Generalized Additive Models (GAMs). Two models were fit: (1) a null model with a single smooth term shared across all cell types, and (2) a full model with separate smooth terms for each cell type identity. Models were generated from equal sampling (n = 8000) of each fetal cell type. Model fits were compared using pseudo-R² to evaluate explanatory power. To assess the differences between cell type smooths, we performed the following three analyses:

##### Spearman correlation

To compare RA signature trajectories between cell types, we computed Spearman rank correlations between the fitted GAM smooths of each pair of cell types, evaluated at simulated points along a shared pseudotime grid (*scipy.stats.spearmanr*). Statistical significance was assessed using two-sided tests, with correction for multiple comparisons across cell type pairs.

##### Wald-like tests for significant divergence

To identify pseudotime regions where RA responsiveness diverged significantly between cell types, we performed a Wald-like test on the difference between fitted GAM smooths. For each pairwise comparison, predicted values and standard errors were extracted from the full GAM model across a shared pseudotime grid. At each pseudotime point, the difference between smooths was divided by the pooled standard error to generate a Wald-like test statistic. Two-sided p-values were computed assuming asymptotic normality and were adjusted for multiple testing across pseudotime using the Benjamini–Hochberg procedure. Contiguous regions of pseudotime exceeding the significance threshold were identified as regions of significant divergence, allowing localization of developmental windows where RA responsiveness differs between cell types. For Figure 5J, the fraction of significant comparisons was plotted along their corresponding pseudotime points for visualization.

##### Absolute area under the curve analysis

To quantify overall differences in RA responsiveness across pseudotime, we computed the area under the curve (AUC) for each fitted GAM smooth. For each cell-type-specific smooth, predicted RA signature scores were evaluated across a uniformly spaced pseudotime grid. The AUC was calculated using numerical integration over this grid, yielding a single scalar summary of cumulative RA responsiveness across development. AUC values were compared between cell types to assess global shifts in RA activity independent of local fluctuations in pseudotime.

### Immunostaining and microscopy

Retinal organoids were fixed in fresh 4% formaldehyde and 5% sucrose in PBS for 50 minutes. Tissue was rinsed three times in 5% sucrose in PBS, then incubated at 4°C in 6.75% sucrose in PBS for 30 min, 12.5% sucrose in PBS for 30 min, and 25% sucrose for 2 hours to overnight. After a rinse in PBS, organoids were embedded in Optimal Cutting Temperature (OCT, Sakura No. 4583) and flash frozen on a block of dry ice. Organoids were stored at -80°C until the day of sectioning. Before sectioning, cryoblocks were warmed to -20°C for 30 minutes. 10 μm sections were collected via cryotome. Sections were dried in an ACD HybEZ oven set to 50°C for 15 minutes, post-fixed in either fresh 4% formaldehyde or 10% NBF for 20 minutes, then stored at -80°C until stained.

For staining, slides were brought to room temperature from storage for 15 minutes and briefly washed with PBS. Slides were blocked with 0.5% Triton, 10% Donkey Serum in PBS for 1 hour. Primary antibody staining solutions were made in blocking buffer using the following antibodies at their corresponding concentrations: goat anti-S-opsin (1:200, Santa Cruz Biotechnology), mouse anti-Rhodopsin (1:500, Invitrogen), mouse anti-SNCG (1:250, Abnova), guinea pig anti-RBPMS (1:50, Invitrogen). Blocking solution was removed from slides, and primary antibody staining solution was left on the slides overnight at 4°C. The following day, the slides were washed three times for 15 minutes each in PBS, then the secondary solution was applied. All secondary antibodies were Alexa Fluor-conjugated (1:400) and made in donkey (Molecular Probes), and were brought to concentration in blocking buffer. Secondaries were incubated with the sample at room temperature for 1-2 hours. Following three 10-minute washes in PBS, sections were stained with Hoechst dye (Biotium) or DAPI (Thermo Fisher Scientific) for 10 minutes at room temperature. Slides were mounted with either SlowFade or ProLong Gold Antifade mountant and sealed with nail polish, and stored at 4°C until image acquisition. Images were taken with a Zeiss LSM 980 confocal microscope with identical settings. 1 μm optical sections were acquired and maximum intensity projections were generated using ZEN Desk.

---

**Figure S1.**
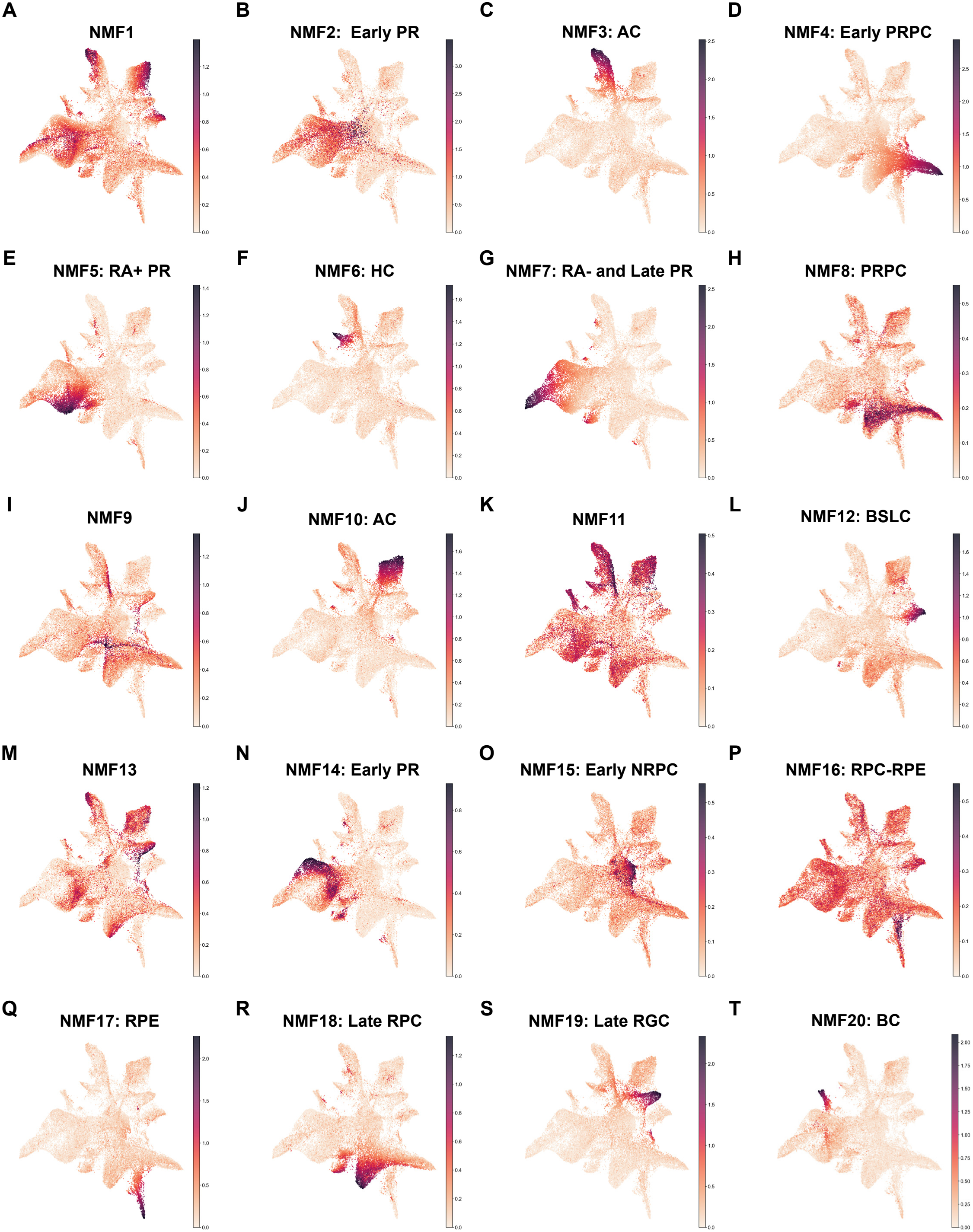
NMF gene expression patterns of human retinal organoids. (**A-T**) UMAPs as in Figure 1B-D, colored by NMF pattern score and separated by individual patterns. NMF patterns are labeled by their pattern number, and their biological relevance if identified.

**Figure S2.**
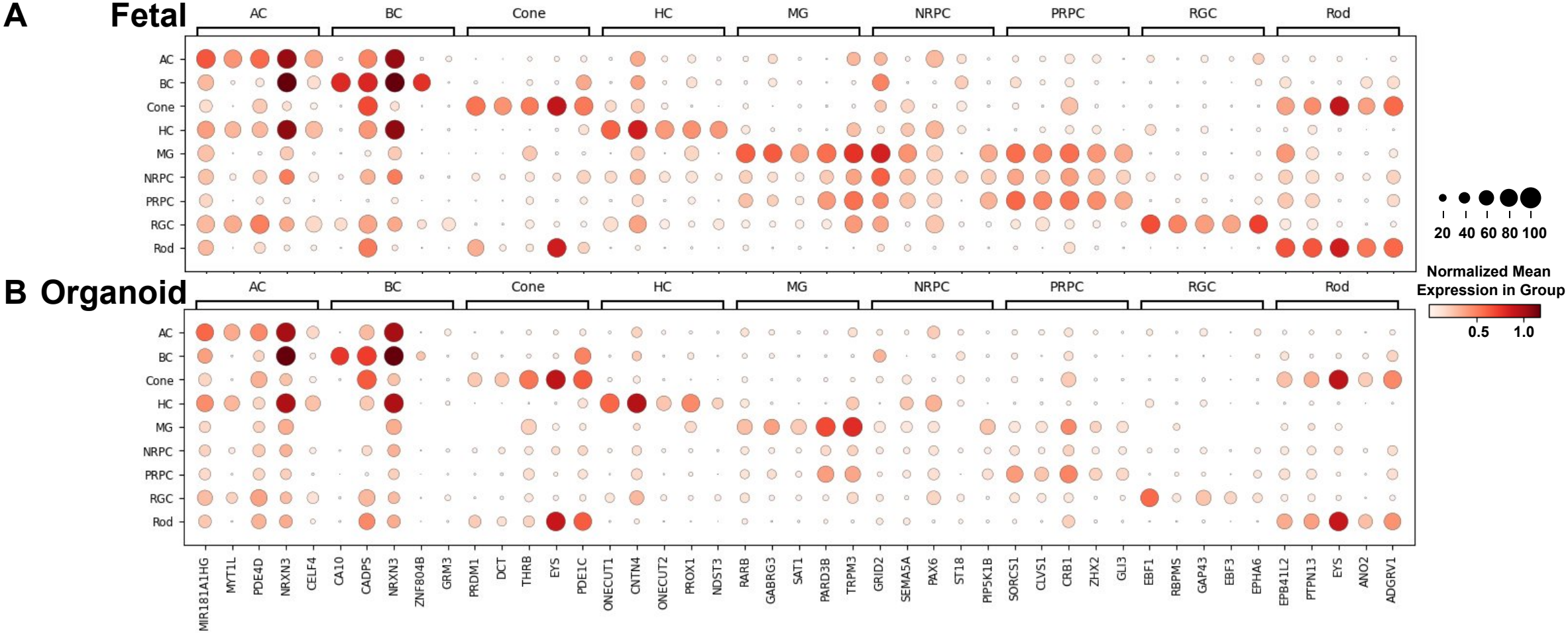
Validation of organoid cell type annotation. (**A-B**) Dot plots of cell type markers in fetal (**A**) and organoid (**B**) datasets. Dot size indicates the fraction of cells expressing each gene; color indicates mean expression in the group.

**Figure S3.**
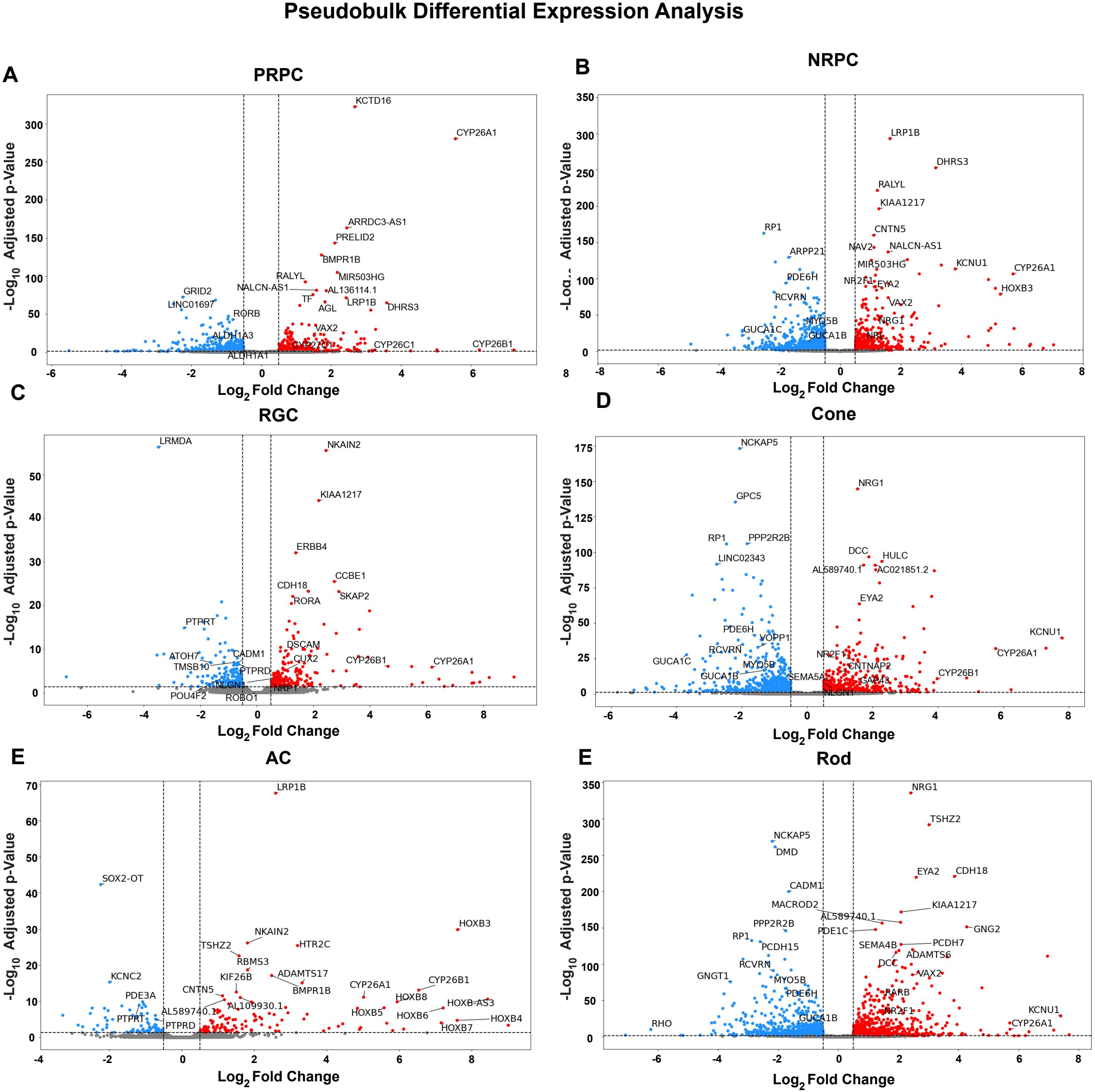
Pseudobulk differential expression in RA- and RA+ organoids. (**A-F**) Volcano plots for pseudobulk DEA, with genes more highly expressed in RA- on the left (blue), and in RA+ on the right (red), separated by: (**A**) PRPCs, (**B**) NRPCs, (**C**) RGCs, (**D**) cones, (**E**) ACs, and (**F**) rods. HCs and BCs not included due to no significantly differentially expressed genes.

**Figure S4.**
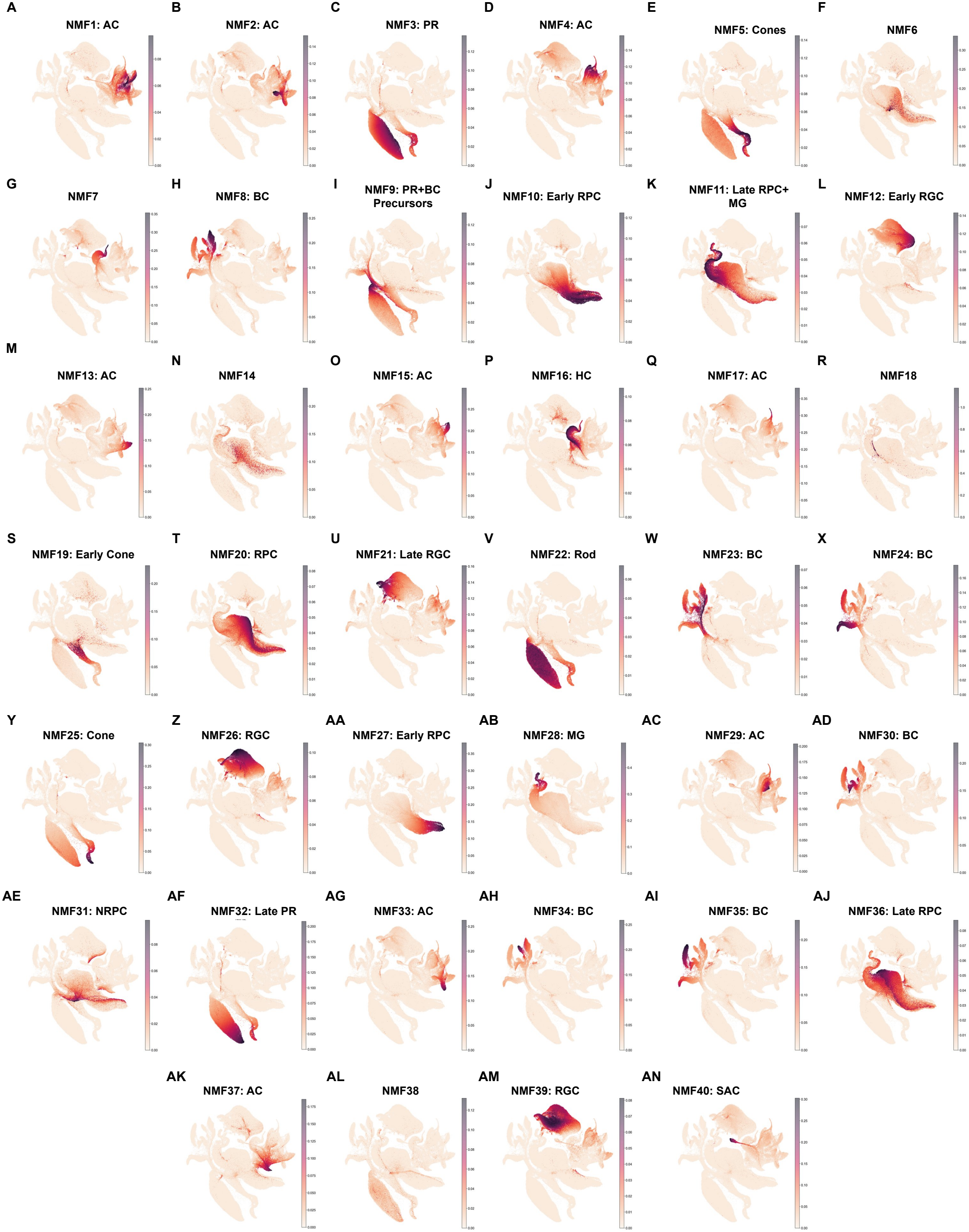
NMF gene expression patterns of human fetal retinas. (**A-AN**) UMAPs as in Figure 3A-D, colored by NMF pattern score and separated by individual patterns. NMF patterns are labeled by their pattern number, and their biological relevance if identified.

**Figure S5.**
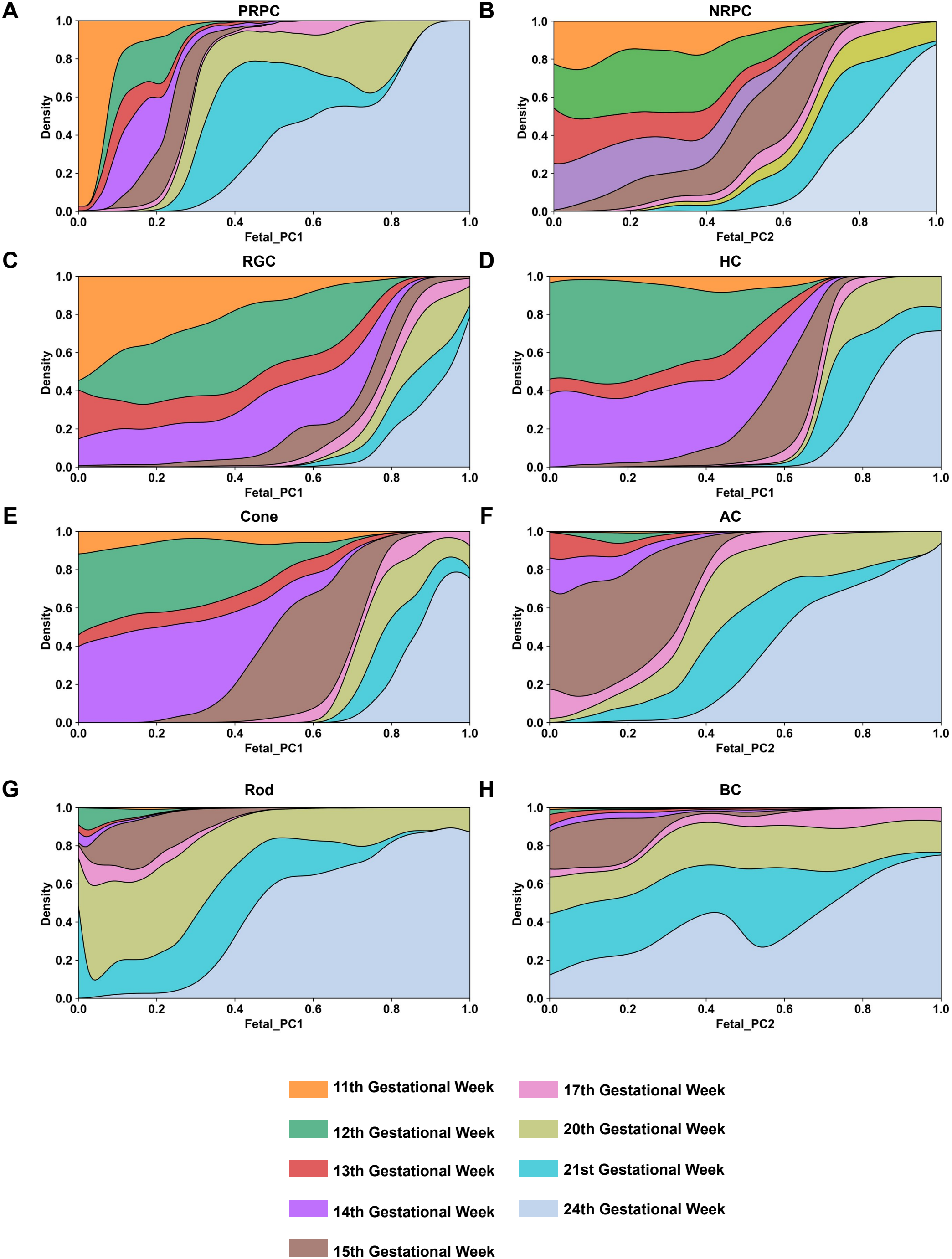
Validation of pseudotime analyses. (**A-H**) Density plots of fetal retinal cell lineages along their putative pseudotime axes identified by PCA. PC1 is plotted for A, C, D, E and G; PC2 is plotted for B, F and H. Colored by developmental week, and separated by: (**A**) PRPC and MG, (**B**) NRPC, (**C**) RGC, (**D**) HC, (**E**) cone, (**F**) AC, (**G**) rod, and (**H**) BC.

**Figure S6.**
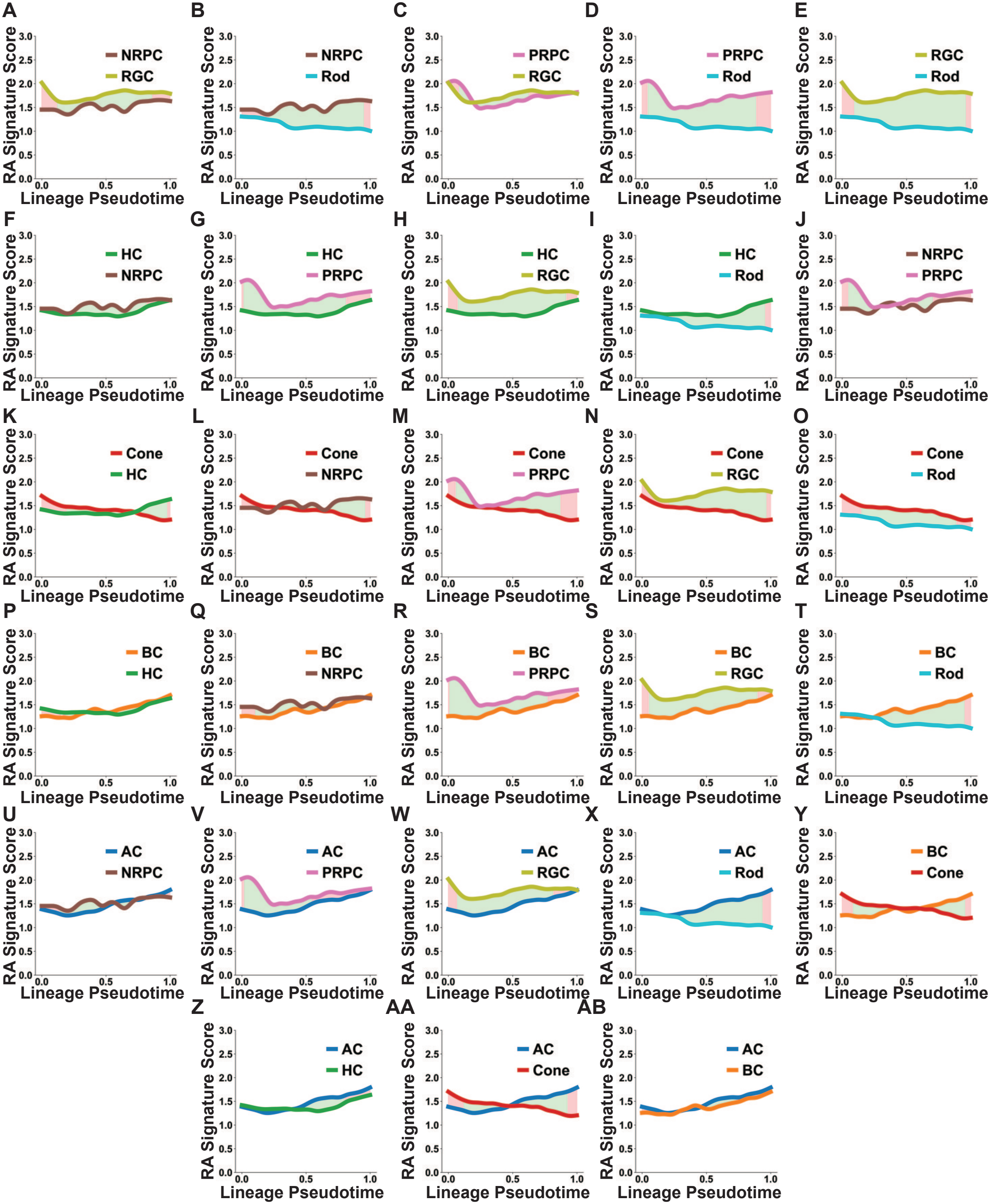
Divergence in RA signatures between cell types over pseudotime. (**A-AB**) Pairwise comparisons of cell type smooths. RA signature score is plotted against lineage pseudotime. Regions of significant divergence are highlighted in green and nonsignificant regions in red.

